# Reading the signs: Neural encoding models generalize from English to ASL in novice signers

**DOI:** 10.64898/2026.12.18.773087

**Authors:** Megan E. Hillis, Rachel Sortino, Yeongji Lee, Rachel G. Pizzie, David J. M. Kraemer

## Abstract

Learning a new language requires the brain to create new mappings between sensory features and semantic meaning. Evidence suggests that early-stage learners rely heavily on their established language to scaffold new learning, but many prior studies only utilize small lists of concrete nouns. Large language models (LLMs) have provided new avenues to probe neural processing of complex semantic information embedded in realistic utterances. Given recent findings that LLMs trained in different languages can be aligned to a shared embedding space with respect to semantic meaning, we sought to determine whether neural representations of language similarly converge on a shared neural substrate in novice learners. In this study, 32 English-speaking, nonsigning participants underwent fMRI scanning before and after a three-week introductory course in American Sign Language (ASL). Not only was a voxelwise encoding model trained on the mapping of LLM embeddings to neural responses to English listening able to predict neural responses to ASL sentences in a region that included bilateral angular and supramarginal gyri, but accuracy of estimated neural features varied with how accurately the participant was able to translate a particular sentence. These results provide the first demonstration that voxelwise encoding models can generalize across languages in novice learners, and in fact, after approximately three weeks of learning, neural pattern similarity between the target language and an established language was meaningfully related to behavioral measures of comprehension.

## Introduction

Learning a new language is a complex task which requires the brain to create new mappings between sensory features (e.g. sounds, written characters, or gestures) and semantic meaning. Semantic representations in multilinguals have been found to partially overlap across languages^1–4^, and the extent of this overlap might be greatest for individuals who are less fluent or begun acquisition later in life, who may use representations of their established language to scaffold new learning^5–7^. In fact, at the earliest stages of learning, the extent of cross-language representation might be a useful marker of comprehension^8^.

However, many studies on this topic, including our own, have relied on small, hand-crafted stimulus sets, often single nouns presented out of context. While such vocabulary lists are a reasonable entry point for total beginners, these stimuli cannot reflect the depth and nuance of even a “basic” working vocabulary, which is estimated to contain about 30,000 words^9^. Recent advances in the capability and availability of transformer-based large language models (LLMs) have led to remarkable strides in neural decoding of natural language^10–14^. Hidden representations of unfolding semantic context in deep neural networks have been shown to linearly predict functional magnetic resonance imaging (fMRI) responses to natural speech listening in a way that generalizes across task (e.g. from audio story listening to silent movie watching^12^) and even varies with individual comprehension of the presented content^10^.

To date, no study has leveraged these methods specifically to examine language acquisition. There is some support for the idea that embeddings from LLMs trained in different languages can be aligned to a similar embedding space thought to represent underlying meaning across languages. For instance, Zada and colleagues^14^ found that an encoding model trained on one group of subjects listening to naturalistic stimuli in their native language could generalize to another group of subjects listening to the same semantic content in a different native language. Thus, particularly if novices use representations of their established language to scaffold new learning, we might expect cross-language generalization to be possible within-subjects. Furthermore, the extent of the model’s ability to predict neural data in the target language should reflect how well the learner can understand what is being presented.

It also remains untested whether cross-language generalization is sensitive to language modality. Hearing non-signers learning a signed language provide a case where the sensory and phonological features of the new language are highly dissimilar from the learner’s prior experience, which is sometimes associated with less cross-language overlap in bilinguals^15^. It is well-established that in native sign/speech bilinguals, sign and speech have overwhelmingly similar neural underpinnings^16^, and show evidence of both cross-language and language-specific processing^3,17^, consistent with findings in spoken multilinguals. However, despite growing demand for sign language education in many countries including the United States^18^ and the documented importance of sign language access^19,20^, very little research has explored how sign language acquisition unfolds in the brain, especially at the earliest stages. In previous studies, we found that noun-level representations of American Sign Language (ASL) were more similar to their translational equivalents in English for novice learners who could correctly recall their meanings versus those who could not^8^ and were more aligned with semantic embeddings from a bag-of-words model *after* a brief lesson compared to before^21,22^, but these studies were limited to just an hour or two of training and a small set of concrete nouns.

In the present experiment, 32 hearing, non-signing adults completed a three-week introductory course in ASL. Prior to learning, participants completed an initial fMRI scan during which they listened to approximately fifty minutes of audio stimuli in English, viewed video clips of 36 simple sentences in ASL (which they could not yet understand), and completed a short comprehension quiz designed to measure how well they followed the English stories. Then, over the following three weeks, participants studied for approximately 15 hours using the language learning app Lingvano (https://www.lingvano.com/). They completed the guided lessons (which include modules on vocabulary, grammar, syntax, and Deaf culture) asynchronously on either a computer or a mobile device. Once per week, participants also met with an expert signer via Zoom for thirty minutes to practice both expressing and comprehending ASL. At the end of the learning phase, they completed a translation quiz (during which they watched video clips of the 36 sentences and were asked to translate them into written English), and returned to the fMRI scanner to watch the video clips for a final time.

We hypothesize that if novice signers rely on semantic representations that overlap with English when comprehending ASL, a voxelwise encoding model trained on the English narratives from session 1 (which the participants understood well) should be able to predict neural responses to the ASL content at session 2. Indeed, we found that not only could the model predict neural responses above chance in many regions associated with language comprehension, but the *accuracy* of estimated neural features varied with how accurately the participant was able to translate a particular sentence. These results provide the first demonstration that voxelwise encoding models can generalize across languages in novice learners. In fact, after approximately three weeks of learning, neural pattern similarity between the target language and an established language was meaningfully related to behavioral measures of comprehension. These results suggest that generalization across languages is a meaningful signal of comprehension in novices, even in the first few weeks of learning.

## Results

### Encoding model accuracy varies with comprehension during English story listening

At Session 1, participants listened to a subset of the short story stimuli utilized by Caucheteux and colleagues^10^ from the Narratives dataset^23^. We selected five stories totaling approximately 50 minutes of English audio listening. One story was presented per functional run.

To assess whether there was a meaningful relationship between GPT-2 embeddings and neural activity during this task, we trained a ridge regression model (utilizing methods from Huth and colleagues^11^, the specifications of which can be found in the Methods section) on each hidden layer of GPT-2, diagrammed in Figure 1A. One run was held out at a time, and the model was trained on the remaining four runs before being tested on the held-out story. For each voxel, the predictions from the held-out run were compared to the observed data with a Pearson correlation, constituting each voxel’s “neural score”. These voxel-level scores were then mean-aggregated at each parcel in the Schaefer 2018 500-parcel atlas^24^ before a group level test against zero (no correlation). Model accuracy for each layer is plotted in Figure 1B.

**Fig 1.**
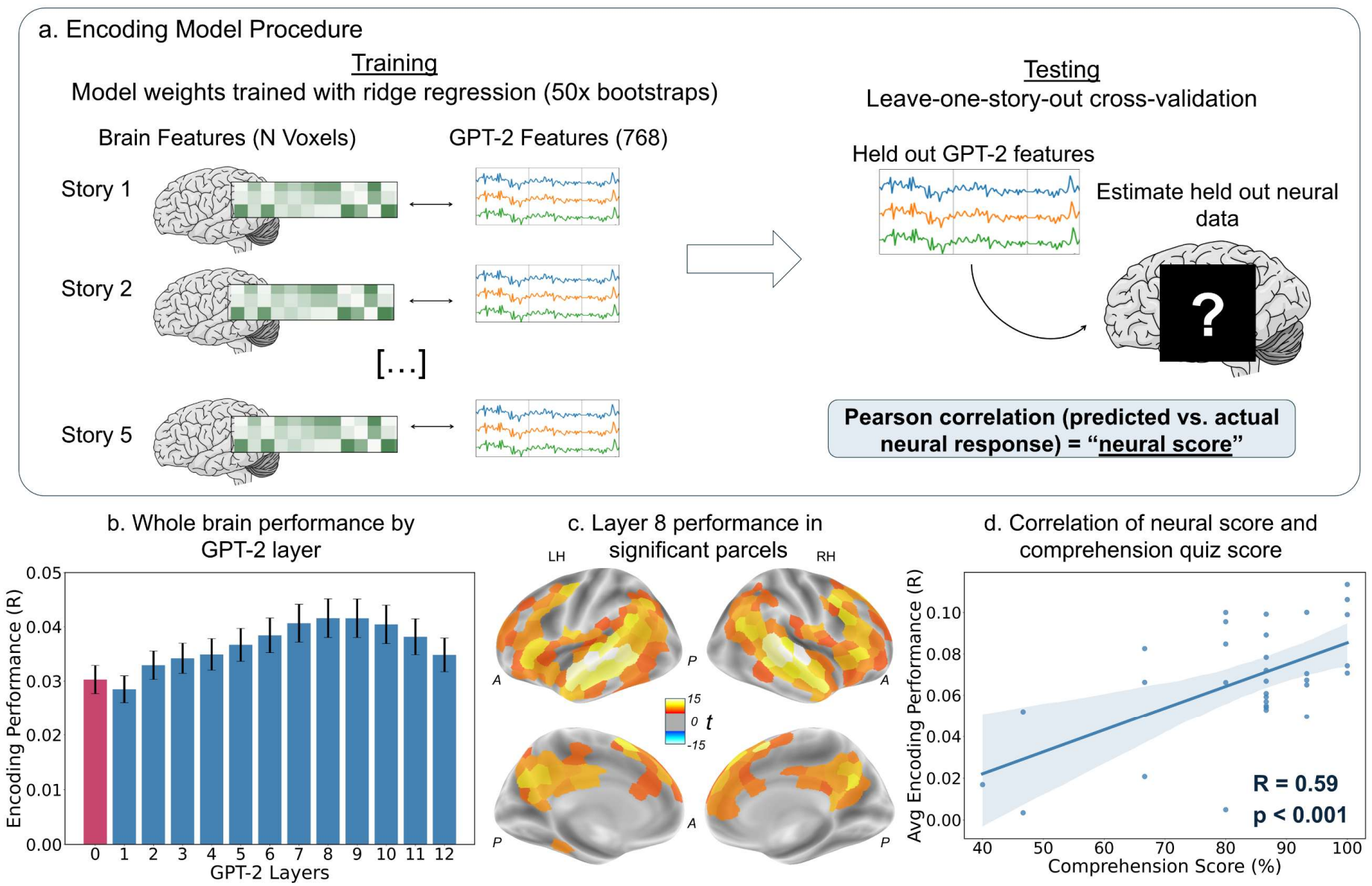
Encoding model estimations of English story listening. A. Holding out one run at a time, we fit a ridge regression model on the mapping of the neural time course to semantic embeddings derived from each layer of GPT-2. B. Across the entire brain, the layer of GPT-2 which produced the highest average model performance was Layer 8. C. Parcels from the Schaefer 2018 500-parcel atlas where Layer 8 performance scores were significantly different from zero (two-tailed test against zero) are shown with a heatmap of t-values. Parcels with permutation-corrected p < 0.05 are shown. D. Correlation of average neural score in the mask of parcels from panel C was significantly correlated with behavioral scores from a comprehension test administered after the scan, indicating that model performance in layer 8 varies meaningfully with how well individual participants understood the semantic content.

Across the entire brain, the layer of GPT-2 which produced the most accurate predictions of held-out neural data was layer 8, consistent with previous work^10^. In 207 parcels where model accuracy was significantly greater than chance (shown in Figure 1C), we then used a Pearson correlation to assess the relationship between participant-level neural scores and behavioral scores from the comprehension quiz administered after the scan. As shown in Figure 1D, neural score was significantly correlated with behaviorally-measured comprehension (R=0.59; p<0.001), indicating that not only was the model able to learn the relationship between semantic and neural features, but that model accuracy on the individual level was related to how well participants understood the semantic content.

### Behavioral ASL translations

After the learning phase and prior to the fMRI scan at Session 2, participants completed a translation task in which they were asked to translate 36 video clips of simple sentences in ASL into written English by typing their best guess into a text box. Because there can be multiple equally valid translations for a given sentence (e.g. “I like apples better than oranges” vs. “I prefer apples to oranges”), we graded the accuracy of these attempted translations using Sentence-BERT (SBERT)^25^, a bidirectional encoding model based on BERT^26^ which is specifically designed for estimating the semantic similarity between two sentences. For each translation attempt submitted by a participant, we used the cosine similarity between SBERT embeddings of the text and the English translation of each video to estimate the similarity (expressed as a value between 0 and 1, where 1 is a perfect match). For two sentences, average score at session 1 was greater than 0.5, indicating that there was semantic information that novices were able to discern without training, possibly due to high iconicity (which refers to a non-arbitrary relationship between a sign’s form and meaning). These two items were dropped from all analyses to ensure that any observed effects are truly the result of learning.

ASL translation scores for session 1 (M=0.16, SD=0.13) and session 2 (M=0.61, SD=0.15) are shown in Figure 2A. As expected, participants performed better at session 2 (post-learning) compared to their guesses at the pre-learning session (paired t-test, *t*(31) = 16.88, p<0.001). Furthermore, to establish a baseline for SBERT similarity scores that could be expected from unrelated strings of text with similar structure and length, we also computed the SBERT similarity between each response and all *other* target sentences which were not the correct target. The average SBERT score across all possible incorrect pairings for all subjects was 0.104, plotted as the dashed grey line surrounded by a 95% confidence band (−0.042-0.321).

**Fig. 2.**
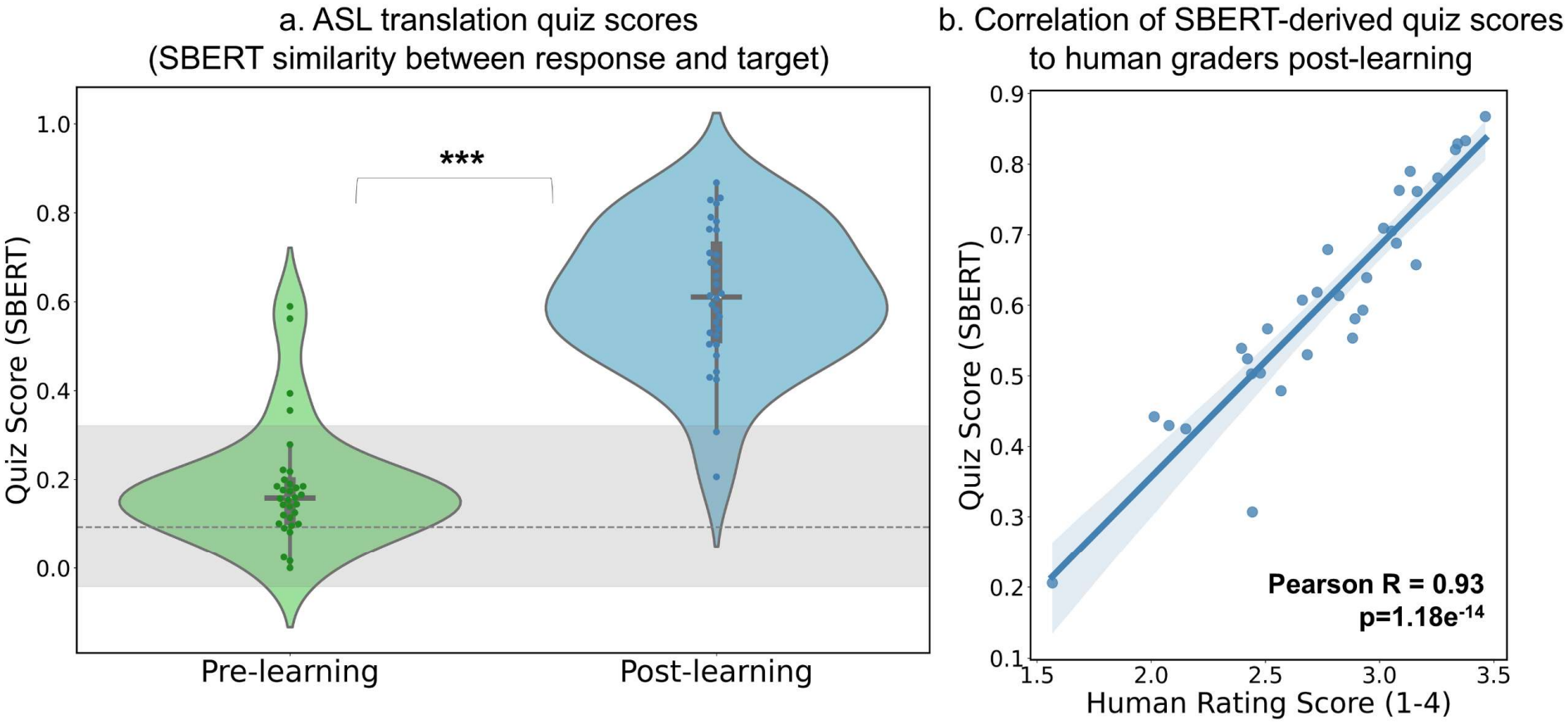
Translation scores for ASL sentences. (A). SBERT similarity scores representing the semantic relatedness of each attempted translation to the intended target sentence. Scores from Session 1 (before any ASL learning) are shown on the left, and Session 2 is shown on the right. Solid grey bars indicate the median in each violin. The dashed line indicates the average score of all incorrect response–target pairings, to help visualize what scores can be expected by chance, surrounded by a shaded confidence band. (B). Correlation of SBERT similarity scores and human-rated scores for each response are shown as a scatter of participant-level averages. The high correlation (R=0.93, p<0.001) confirms that SBERT captures variance in semantic relatedness in a way that reflects human understanding.

To validate that the SBERT similarity metric is a meaningful estimation of translation accuracy, each translation was also scored by four human raters. These participants were instructed to pretend to be a teacher grading a translation quiz, and to rate each response from 1-4, where 1 indicates no semantic relatedness to the target sentence and 4 indicates that the response has the exact same meaning as the target (even if exact wording varies). The responses averaged across raters were highly correlated with SBERT similarity scores (Pearson R = 0.93, p<0.001), as shown in Figure 2B.

### Encoding of ASL sentences is related to comprehension in bilateral angular gyrus

Once we had identified neural parcels where the mapping of semantic to neural features was meaningfully related to comprehension under the best possible conditions (within-session, within-language, and in a language participants knew well), we sought to test whether a similar model was able to generalize to the Session 2 (post-learning) ASL task.

Again, we trained a voxelwise ridge regression model on the English narrative listening data from Session 1, but rather than holding out one English run per fold, this time the model was trained on all 50 minutes of English listening and tested on fMRI data from the ASL sentence-watching runs administered 3 weeks later at the end of the learning phase. We again aggregated the voxelwise results by parcel from the 500-parcel Schaefer atlas^24^ (this time, restricting the mask to the 207 parcels which were significant in the English version; shown on the semi-inflated surface in Figure 1B), yielding a single “neural score” for each parcel, participant, and ASL sentence.

#### Hierarchical clustering of parcels

Approximating methods used in prior work for amplifying signal from complex neural representations^8,27,28^, we next hierarchically clustered parcels into “networks”. Since the voxel-level neural data were already aggregated into functionally defined parcels, and it is not necessarily the case that parcels representing similar cross-language semantic information would be spatially contiguous, hierarchical clustering was performed based on patterns of ASL encoding accuracy with no spatial constraints (detailed fully in the methods, as well as Supplemental Figure 1A). The six resulting networks of parcels and the dendrogram of this solution are shown in Figure 3A.

**Fig 3.**
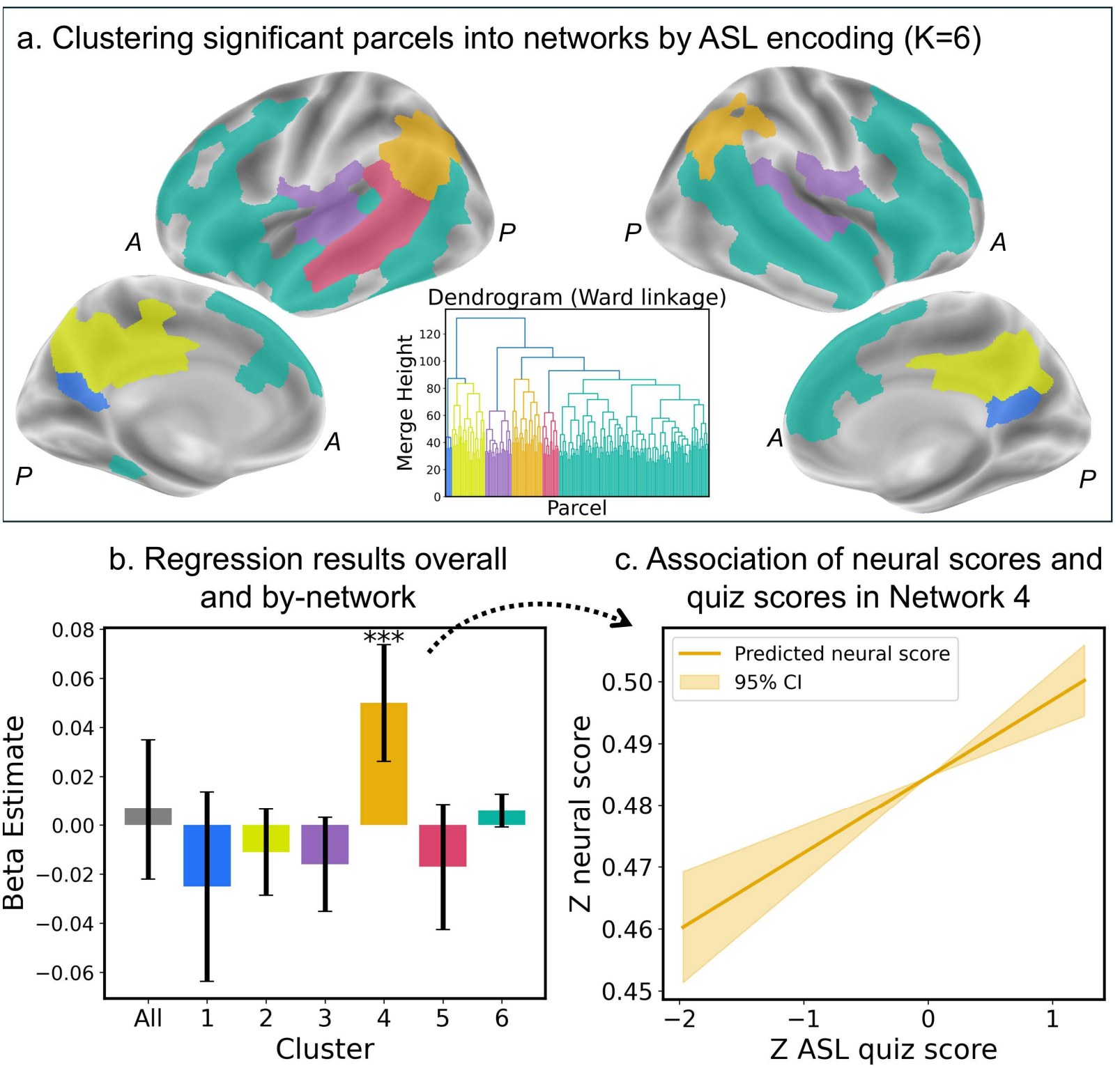
Hierarchical clustering and linear mixed effects estimation of ASL scores. (A.) The 207 selected parcels were clustered based on encoding model accuracy for ASL trials. The six resulting networks are shown on the semi-inflated FSAverage6 surface. (B.) Beta estimates for neural score as a predictor of quiz score in a linear mixed effects regression are plotted for each model, one which included all six networks in grey as well as colored bars representing each network. Asterisks indicate significance after FDR correction (* = p<0.05, ** = p< 0.01, *** = p<0.001). (C.) For network 4, the slope of the relationship between neural score and behavioral quiz score is plotted with a 95% confidence band.

We then fit a linear mixed effects regression model for the entire superset of networks as well as a separate model for parcels within each network to assess the relationship between neural scores and behavioral translation scores (modeling subject, item, and network as random effects). FDR-corrected beta estimations for each network as well as the entire superset are shown in Figure 3B and summarized in Table 1.

**Table 1.** LMER results overall and by network Table 1. Linear Mixed Effects Model results for a single model containing all networks as well as models fit for each network separately. Normalized beta estimates, confidence intervals, marginal R^2^, and FDR-adjusted p-values are provided.

| Model | β | CI | Marginal R<sup>2</sup> | p-adj |
|---|---|---|---|---|
| All Networks | 0.007 | -0.022-0.035 | 4.35e-05 | 0.651 |
| Network 1 | -0.025 | -0.064-0.014 | 0.0005 | 0.218 |
| Network 2 | -0.011 | -0.029-0.007 | 8.91e-05 | 0.228 |
| Network 3 | -0.016 | -0.035-0.003 | 0.0003 | 0.074 |
| Network 4 | 0.05 | 0.026-0.074 | 0.0018 | **<0.001\*\*\*** |
| Network 5 | -0.017 | -0.043-0.009 | 0.0002 | 0.218 |
| Network 6 | 0.006 | -0.001-0.013 | 3.89e-05 | 0.194 |

One network showed a significant relationship between neural score and behavioral quiz score (Figure 3C). In network #4, which included bilateral angular gyrus, supramarginal gyrus, and intraparietal sulcus, neural scores were higher for trials where participants were able to more accurately translate that item into English. The significant association (β=0.05, adjusted p<0.001) indicates that a one standard deviation increase in quiz score corresponded to an estimated 0.05 standard deviation increase in neural score in this network on any given trial, after adjusting for subject and item level effects. The model’s marginal R^2^ was 0.002, indicating that quiz score accounted for 0.2% of neural score variance. This result was also robust to other possible clustering solutions (see Supplementary Figure 1B).

To further confirm that this relationship between neural score and behavioral scores truly emerges as a result of learning, we conducted a negative control analysis by repeating the same procedure on data from session 1 (pre-learning) where participants had viewed the same ASL video clips in the scanner. As expected, there was no significant prediction of neural score anywhere in the brain at this time point (see Supplementary Figure 2).

## Discussion

These results reveal that not only can semantic information (as modeled by GPT-2) be reliably detected in novice signers by a model which is trained on a different language and modality (English), but that the accuracy of such a model is correlated with individual differences in how well students learned the ASL content. These findings extend prior research in two major ways: first while previous work suggests that multilingual models (which are trained on multiple languages) can generalize across subjects with different native languages^14^, our results show that cross-language generalization is possible within-subjects, even when those subjects just a few weeks into learning. Secondly, our results not only corroborate previous findings that model alignment tracks behaviorally-measured comprehension in a unilingual context^10^, but that the association between model performance and comprehension holds across languages.

Of particular relevance to the current work, Caucheteux and colleagues^10^ found that in a story-listening task, not only were the representations of sentences by the middle layers of GPT-2 correlated with neural representations of those same sentences in human brains, but the strength of this correlation predicted individuals’ scores on a behavioral comprehension test administered after the scan, suggesting that this similarity is indeed driven by individual comprehension of the stories’ semantic meanings rather than a number of lower-level features. Our findings from the within-session analysis of English stories (Figure 1) provide a strong replication of this work, as well as demonstrating that the model weights derived from the same set of English stimuli can be applied to novel data from a separate scan three weeks later and content presented in a different language and modality.

Prior work suggests that late or less proficient language learners may activate representations of their established language during comprehension more than balanced multilinguals^5–7^. Specifically in the case of signed languages, fine-grained conceptual information may be language-specific in bilinguals^3^ but shared across languages in novices^8^. It may be the case that these partially shared semantic representations are what allow a voxelwise encoding model to generalize across language, which could indicate that there may be a stage in the learning trajectory where diverging language representations make cross-decoding performance worse, even as proficiency continues to increase. Future research could include more advanced learners or compare early and late multilinguals to assess when in the learning trajectory overlap shifts from being a hallmark of successful understanding to a hallmark of late acquisition or lower fluency. This methodology could prove a useful tool to answer prevalent questions about coactivation and inhibition in the multilingual brain.

A limitation of this analysis is the use of semantic embeddings derived from a GPT-2 model trained exclusively in English, since to our knowledge no LLM training corpora of signed languages currently exist. We anticipate that in this sample of extremely novice signers who are fluent in English, these embeddings still provide an accurate model of semantic information over time. A number of studies have supported the idea that LLM embedding spaces represent a generalized semantic space that is not necessarily reliant on language-specific features. For example, one study by Tang and colleagues^12^ found that encoding models could even generalize between linguistic and non-linguistic tasks (e.g. story listening versus silent movie watching). However, future research should probe learners of languages which afford similar model training architectures so that the utility of unilingual and multilingual models can be directly tested.

By linking cross-language model accuracy to individual learning outcomes (translation ability measured behaviorally before the final scan), these findings move beyond simply detecting shared representations to demonstrating their relevance for comprehending a newly-learned language. Using innovative tools to measure neural responses to rich, naturalistic stimuli, we show that neural patterns that are learnable by a voxelwise encoding model in students’ native language generalize to a language that they have just begun to learn, and further, that the success of this model tracks which semantic content an individual actually understood. Tracking how cross-language encoding accuracy changes with expertise can offer a promising route to further study of not only how languages overlap and diverge in the multilingual brain, but how those representations are transformed over the course of the learning trajectory.

## Methods

### Participants

Fifty-two participants enrolled in this study. Four withdrew during the first scan session, and an additional two were discarded based on excessive motion during the scan. Thus, forty-six participants completed session 1 and began the ASL learning period. Of these, an additional fourteen participants did not complete the three-week course, resulting in a final sample of N = 32 who completed both scan sessions and a sufficient amount of ASL training between (20 female, 1 non-binary, 1 declined to report gender; mean age = 26.67 years, SD=7.86 years). All participants were fluent English speakers who reported no prior knowledge of any signed languages. Participants provided informed consent prior to each day of data collection and were compensated with either curricular extra credit or a small monetary reward. All protocols were approved by the Dartmouth Committee for the Protection of Human Subjects.

### Stimuli and Design

#### Spoken Narratives in English

At session 1, participants listened to 62 total minutes of natural narrative speech drawn from the stimulus set utilized by Nastase and colleagues^23^ and subsequently Caucheteux and colleagues^10^. From the stimulus set we selected five stories with durations between nine and fifteen minutes each.

The full description of each audio stimulus can be found in the original publication. Three of the selected stories were recorded live at The Moth, a non-profit event where storytellers perform short autobiographical narratives. These were “I Knew You Were Black” by Carol Daniel, “Pie Man” by Jim O’Grady, and “Reach for the Stars One Small Step at a Time” by Richard Garriott. The stimuli can be found in the original dataset labelled as “black”, “pieman_pni” and “slumlordreach”. “Reach for the Stars” was originally combined with another story (“Slumlord” by Jack Hitt). Due to time constraints, we omitted “Slumlord” from the present study, slicing the “slumlordreach” audio file and transcript at the break between the two stories. The resulting audio file for “reach” alone was 13.7 minutes in length.

In addition to these three autobiographical narratives, we selected two other stories from the Narratives dataset stimuli utilized by Caucheteux and colleagues^10^. These were “The Man Who Forgot Ray Bradbury”, a short story read aloud by author Neil Gaiman, and “Merlin”, a retelling of an episode from the BBC TV series of the same name by an anonymous participant in a previous study. These can be found in the original dataset under the labels “forgot” and “merlin” respectively.

Timestamped word-level transcripts of all five stories were created with the forced aligner *gentle*^29^ and used to segment the semantic and neural data.

#### ASL Target Stimuli

Participants’ ASL comprehension was assessed using video clips of 36 sentences and 12 concrete nouns in ASL. The clips were drawn from free practice ASL quizzes published by Dr. Bill Vicars (www.lifeprint.com, used with permission). For the nouns, additional single-sign clips were sourced from the ASL-LEX database^30,31^. Each of these videos was repeated three times, such that a single stimulus clip contained three successive repeats of the content. All stimuli were selected based on the vocabulary included in the curriculum of the Lingvano course, such that participants who had completed the 15 hours of training were likely to have been exposed to all of the presented signs (although the exact videos were never used in any part of the learning phase).

#### English Target Stimuli

For direct comparison between a well-known and newly learned language, homologous clips of the selected sentences and nouns were recorded in English by a lab volunteer, with efforts to mimic the style of the ASL videos, including the repetition of the sentence three times per clip. Mirroring the methods used on the narrative stimuli, timestamped transcripts of each English audiovisual clip were created using the forced aligner software *gentle*^29^.

### Procedure

This study consisted of four phases: an initial survey and fMRI scan prior to ASL exposure, a three-week learning period where participants completed digital lessons in ASL, a second fMRI scan administered alongside a post-learning survey, and a follow-up survey distributed four months after Scan 2. The procedure for each of these phases is diagrammed in Figure 4.

**Figure 4.**
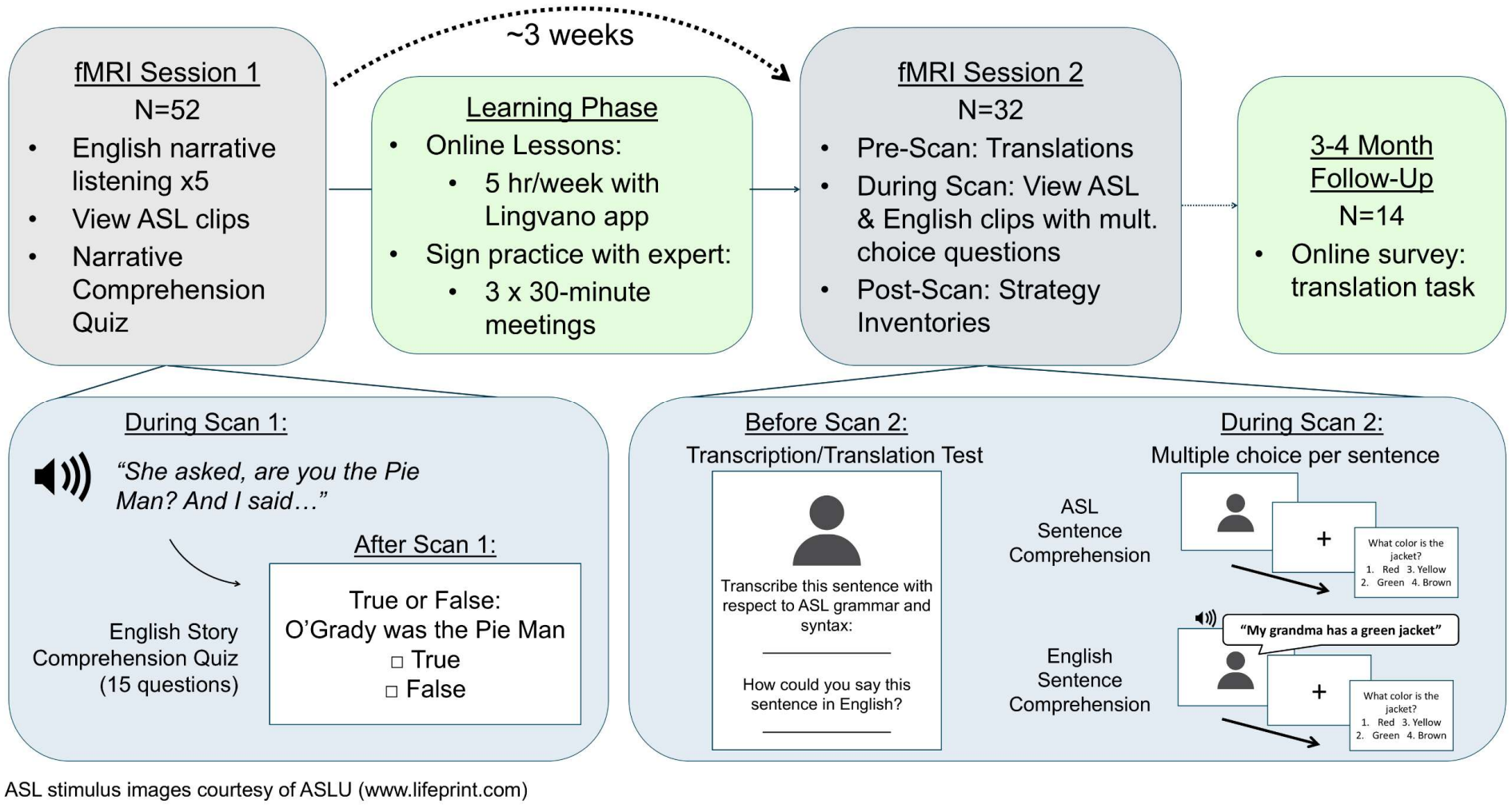
Procedure for each phase of the study. The top row shows the time course of each activity: fMRI session 1, the learning phase which began immediately after and ran for approximately three weeks, the second fMRI session, and the follow-up recall test administered 3-4 months later. The bottom row diagrams relevant activities completed at each of the two in-person sessions. The ASL video screenshot displayed is copyright of ASLU (www.lifeprint.com), used with permission.

#### Pre-Learning Scan

Prior to any exposure to the ASL lessons, participants completed the first fMRI scan. During this session, they primarily listened to the five narrative stimuli described under Stimuli and Design. The order of the five narratives was counterbalanced across participants. Then, in the final two functional runs, participants saw each ASL target stimulus once with occasional brief attention checks (via an n-back question). These trials serve as the naïve timepoint, during which participants do not have access to the semantic meanings of the signs.

#### Pre-Learning Survey

After Scan 1, but before the learning phase began, participants completed a brief survey on Qualtrics (Qualtrics, Provo UT). This survey consisted of two tasks. First, participants answered a set of multiple-choice comprehension questions about the narrative stimuli that they heard in the scanner. Then, they saw each of the ASL sentence and noun clips in the stimulus set, and were asked to type in a guess for what the sign(s) in each video could mean.

This was done to help measure the transparency of the stimuli prior to learning. When these activities were completed, participants were redirected from the survey to the Lingvano app and given instructions on how to make their account.

#### Learning Period

For a three-week period between the scans, participants completed lessons in ASL through the Lingvano app (https://www.lingvano.com/). They completed the guided lessons (which include modules on vocabulary, grammar, syntax, and Deaf culture) on their own time on either a computer or a mobile device. They were instructed to complete five hours of practice per week (15 total over three weeks) and to fill out a log documenting the time spent.

Through the institutional dashboard in the app, we were able to measure how many lesson modules they completed. Once per week, participants also met with an expert signer via Zoom for 30 minutes. During these meetings, they were instructed to converse about any topics they wished, and to practice both expressing and comprehending ASL.

#### Post-Learning Survey

At least three weeks and no longer than five weeks after the initial scan, participants returned for a second session. Immediately before entering the scanner, they completed a comprehension test. During this activity, they were shown each of the stimuli (36 sentences and 12 nouns) and asked to type two things into the survey: a direct transcription of the glosses for the ASL sign(s) shown in the clip, respecting the grammar and syntax in the video to the best of their ability, and a translation of the content to written English using English grammar and syntax. After this, they also completed a number of surveys meant to capture details about their experiences and perceptions of the learning phase. These included a modified version of the Strategies in Language Learning (SILL) Survey^32^, a single Likert rating of their level of anxiety about communicating in ASL (as well as a rating of their own trait anxiety), and a checklist of which features in the Lingvano app they used.

#### Post-Learning Scan

Immediately after this task, participants completed a second fMRI scan. Over three functional runs, participants viewed all of the sentence and noun stimuli followed by a comprehension multiple choice question for each. They responded to the comprehension questions by pressing a button with either hand (‘1’ or ‘2’ were pressed with the left hand and ‘3’ or ‘4’ with the right. The order of the multiple-choice answers for each question was randomized for every participant). Trials were presented in between jittered fixations of 3-6s. After these runs, participants completed two functional runs of the same comprehension task in English. As with the previous studies, the English runs were always presented last to avoid informing the participant of the full set of stimuli and making it easier to “guess” the semantic content of ASL stimuli that they were unsure of.

#### Four Month Follow-Up

Participants were contacted again and invited to complete the translation task for a final time to measure longer-term retention of the material approximately 4 months after the final scan. Due to the low response rate (N=14), these data are not analyzed in the present paper.

### fMRI Data Acquisition

Brain images were acquired using a 3 Tesla Siemens PRISMA fMRI scanner with a 32-channel head coil. At the beginning of each of the two sessions a single high-resolution T1-weighted anatomical scan was collected. Then 2D EPI sequences were collected with a 240 mm^2^ field of view to provide full brain coverage over 46 slices (Flip angle = 79°; TE = 28 ms; TR = 1500 ms; 4×4×4mm voxels). In the scanner, stimuli were presented using PsychoPy^33^ version 2023.2.1 (using Python 3.10). At session 1, there were eight functional runs, while for session 2 there were five.

### Image Preprocessing

Brain images from both datasets were preprocessed with preprocessing performed using *fMRIprep* 24.1.1^34,35^, which is based on *Nipype* 1.8.6^36^. As recommended by the software developers, boilerplate text generated by fMRIprep is reproduced exactly in Supplemental Information.

A cortical mask derived from the Schaefer parcellation atlas^24^ was then applied to the functional images, removing all voxels that are not in the cortex. Following masking, the images were further processed using Nilearn’s signal.clean tool (RRID:SCR_001362) to perform normalization, detrending, high pass filtering, and removal of confounds such as motion spikes (volumes with absolute or global motion greater than three standard deviations), translation and rotation in the X, Y, and Z planes, global signal and CSF.

### Modeling Semantic Features

To model the time course of semantic information in each stimulus (both the English narratives and the sentence stimuli), we calculated word-by-word embeddings for each layer of GPT-2 (an input layer and 13 hidden layers) using a sliding context window of the maximum size (1024 tokens), which allows the semantic embeddings to capture not just individual words or sentences, but rich semantic context especially in the longer narrative stimuli. These vectors were then downsampled to match the frequency of the fMRI runs (TR=1.5 seconds) using a 3-lobe Lanczos filter, similar to the method employed by Huth and colleagues^11^, yielding a single semantic vector for each TR of neural data. After downsampling, the stimuli were normalized (z-scored) within story. The result is a single, normalized semantic embedding for each TR, representing the general semantic context of the complex stimulus at that moment of the scan.

### Voxelwise Ridge Regression

Cleaned and masked fMRI data was then split into training and test sets for modeling. We fit a regularized ridge regression model to produce a weighted sum of semantic features at each voxel (computed as the dot product between the model weights and semantic features). One major challenge in creating these mappings is the relatively low temporal resolution of the BOLD signal. While spoken English can convey over three words per second^37^, fMRI analysis is limited by the sampling rate (in this case, 1.5 seconds per volume) as well as the time course of the hemodynamic response (whereby the measurable changes in blood oxygenation elicited by neural activity occur and dissipate over several seconds following a stimulus^38^). One method for estimating this response function is to fit a linear finite impulse response (FIR) model at each voxel, which calculates regression weights for a canonical hemodynamic response function (HRF) at a specified number of temporal delays (here, four), to help account for various vascular dynamics in different areas of the brain.

This was accomplished using bootstrapped ridge regression based on the methodology of Huth and colleagues^11^, which tunes the hyperparameters of this model over 50 bootstraps, holding out 20-second chunks on each iteration. This process is completed entirely within the training dataset. Then, resulting weights from this model are used to generate predicted values for the held-out test data, and model accuracy (“neural score”) is calculated as a Pearson correlation between these estimated values and the observed data.

As described under Results, we analyzed these data in two phases: first, to validate the model, we trained and tested within session and task, iteratively holding out one narrative run at a time. The resulting neural scores were also compared to behavioral scores from the English comprehension quiz to assess whether encoding accuracy was meaningfully related to how well participants understood the English content. Secondly, we trained a model on all five English narrative runs and tested it on the sentence trials from session 2. For both tasks, voxel-level results were aggregated into parcels from the 500-parcel Schaefer^24^ atlas, and significance was tested with an FDR-corrected t-test against chance at each parcel.

## Predicting neural score in ASL Encoding Networks

The English story listening task yielded 207 significantly predictive neural parcels, which is a large number of features relative to observations (36 target sentences in ASL). Before the linear mixed model, we clustered these neural parcels into “networks” based on the similarity of their ridge model performance across ASL trials. This was accomplished with an agglomerative hierarchical clustering algorithm with Ward linkage (implemented with SciKit-Learn^39^). Because it is not necessarily the case that parcels representing similar semantic information would be spatially contiguous, this spatially-invariant method was chosen over a traditional fMRI spatial cluster threshold, in line with prior work^8,27,28^. This method requires specification of an *a priori* number of clusters (K). Considering several common methods of selecting K (articulated fully in Supplemental Figure 1A), we determined the optimal number of clusters to be six.

Each of these clustered “networks” of parcels was then assessed for whether neural score on the ASL trials reflects individual comprehension as captured by the behavioral quiz. This was accomplished with a Linear Mixed Effects Regression model fit using pymer4^40^, a Python implementation of lme4^41^, using subject, item, and region as random effects. Once this model had been fit for each network, the final beta estimations were FDR-corrected for six tests. Estimates for the entire superset of parcels as well as each individual network are shown in Figure 3B and summarized in Table 1.

